# *CYP4F2*3* (V433M) Polymorphism Impacts Benzalkonium Chloride Metabolism in an Alkyl Chain Length-Dependent Manner

**DOI:** 10.64898/2026.12.14.774034

**Authors:** Linxi Zhu, Ryan P. Seguin, Nathan Alade, Kenneth E. Thummel, Libin Xu

## Abstract

Benzalkonium chlorides (BACs) are a class of quaternary ammonium compounds widely used as disinfectants and preservatives with widespread human exposure and documented toxicities. BACs are cleared primarily by hepatic cytochrome P450 (CYP)-mediated ω-hydroxylation by CYP4F2 and CYP4F11, and by (ω-1)-hydroxylation by CYP2D6 and CYP4F12, with CYP4F2 contributing more to the metabolism of longer-chain BACs. Genetic polymorphisms in these enzymes may therefore contribute to interindividual variability in BAC clearance. The common *CYP4F2*3* (V433M, rs2108622) variant reduces the metabolism of other CYP4F2 substrates such as vitamin K, but its effect on BAC metabolism has not been investigated. In this study, we used genotyped human liver microsomes (HLM) pooled from 10 donors each of *CYP4F2*1/*1*, *\*1/*3*, and *\*3/*3* to evaluate the metabolism of C12- and C16-BAC, and used quinidine to assess the contribution of CYP2D6. CYP4F2 protein abundance was significantly reduced only in *\*3/*3* HLM (23% of *\*1/*1*), whereas CYP4F11 abundance was not significantly changed. Parent C16-BAC depletion was significantly reduced in *\*3/*3* HLM (65.9% remaining vs 29.2% in *\*1/*1*), but C12-BAC depletion was not significantly affected. Total ω-oxidation was lower in *\*3/*3* HLM for both BACs, with a larger decrease for C16-BAC. A compensatory increase in (ω-1)-oxidation was found for C16-BAC in an allele-dependent manner, but not for C12-BAC. Quinidine inhibited (ω-1)-oxidation of both chain lengths without affecting ω-oxidation, with a greater effect on C12-BAC than C16-BAC. These findings indicate that the *CYP4F2*3* allele reduces BAC metabolism in a chain-length-dependent manner, with a larger impact on the clearance of longer-chain BACs.

**Significance statement:** Benzalkonium chlorides (BACs) are widely used disinfectants and preservatives with known human toxicities, yet the genetic factors governing their clearance are uncharacterized. We show that the common *CYP4F2*\*3 polymorphism impairs the metabolism of long-chain C16-BAC, while triggering a compensatory increase in CYP2D6-mediated (ω-1)-oxidation. In contrast, short-chain C12-BAC clearance remains largely unaffected. These results establish that *CYP4F2* genetic variation and chemical structure jointly dictate BAC detoxification, informing future human toxicological risk assessments.

## Introduction

Benzalkonium chlorides (BACs) are a class of quaternary ammonium compounds widely used as disinfectants and antimicrobial preservatives in consumer, medical, and industrial products.^1,2^ Commercial formulations typically contain mixtures of BACs with varying even-carbon alkyl chains (C8 to C18), with C12-, C14-, and C16-BAC being the most prevalent.^3^ The extensive use of BACs results in significant human exposure through dermal contact, inhalation, and ingestion. Recent biomonitoring studies demonstrate their widespread presence in human blood, urine, and feces.^4–7^

In addition to their widespread human exposure, BACs are associated with a wide range of toxicities. Clinically, chronic exposure may lead to occupational asthma, contact dermatitis, and corneal neurotoxicity.^8–10^ Animal studies demonstrate that dosed or ambient exposure to BAC disinfectants causes severe adverse outcomes, including neural tube defects and decreased reproductive function in rodents.^11^ C10- and C12-BACs were found to be potent inhibitors of 3β-hydroxysterol Δ^7^-reductase (DHCR7), leading to the accumulation of the highly oxidizable precursor 7-dehydrocholesterol.^12^ In addition to cholesterol biosynthesis, BACs also disrupt lipid homeostasis in neonatal mouse brains after BAC exposure through the dams.^13^ The severity of these toxic effects is highly dependent on the alkyl chain length, and the relative toxicity of different homologs varies by tissue.^14^ Importantly, tissue distribution studies reveal that BACs accumulate heavily in the kidney and lungs but remain at relatively low levels in the liver.^14,15^ This low hepatic accumulation is attributed to extensive cytochrome P450-mediated metabolism in the liver, which is a major pathway for BAC metabolism and detoxification.

The metabolism of BACs involves two primary cytochrome P450 (CYP) pathways (Figure 1). The major ω-oxidation pathway is catalyzed by CYP4F2 and CYP4F11, which convert the parent BAC into a primary ω-hydroxy metabolite and then a sequential carboxylic acid metabolite. The minor (ω-1)-oxidation pathway is catalyzed by CYP2D6 and CYP4F12, producing (ω-1)-hydroxy metabolite, which can be further metabolized to (ω-1)-ketone.^16^ The relative contribution of these specific enzymes depends directly on the BAC alkyl chain length, with CYP4F2 playing an increasingly dominant role in metabolizing longer-chain BACs.^17^ This overall CYP-mediated oxidation process serves a critical detoxifying role. Specifically, the resulting oxidized metabolites exhibit greatly diminished capacity to inhibit DHCR7.^16^ Additionally, the ω-hydroxylated metabolites show significantly lower cytotoxicity in human proximal tubule epithelial cells than the parent BACs.^18^ Consequently, BAC cellular accumulation and toxicity may depend on the capacity of these enzymatic pathways.

**Figure 1.**
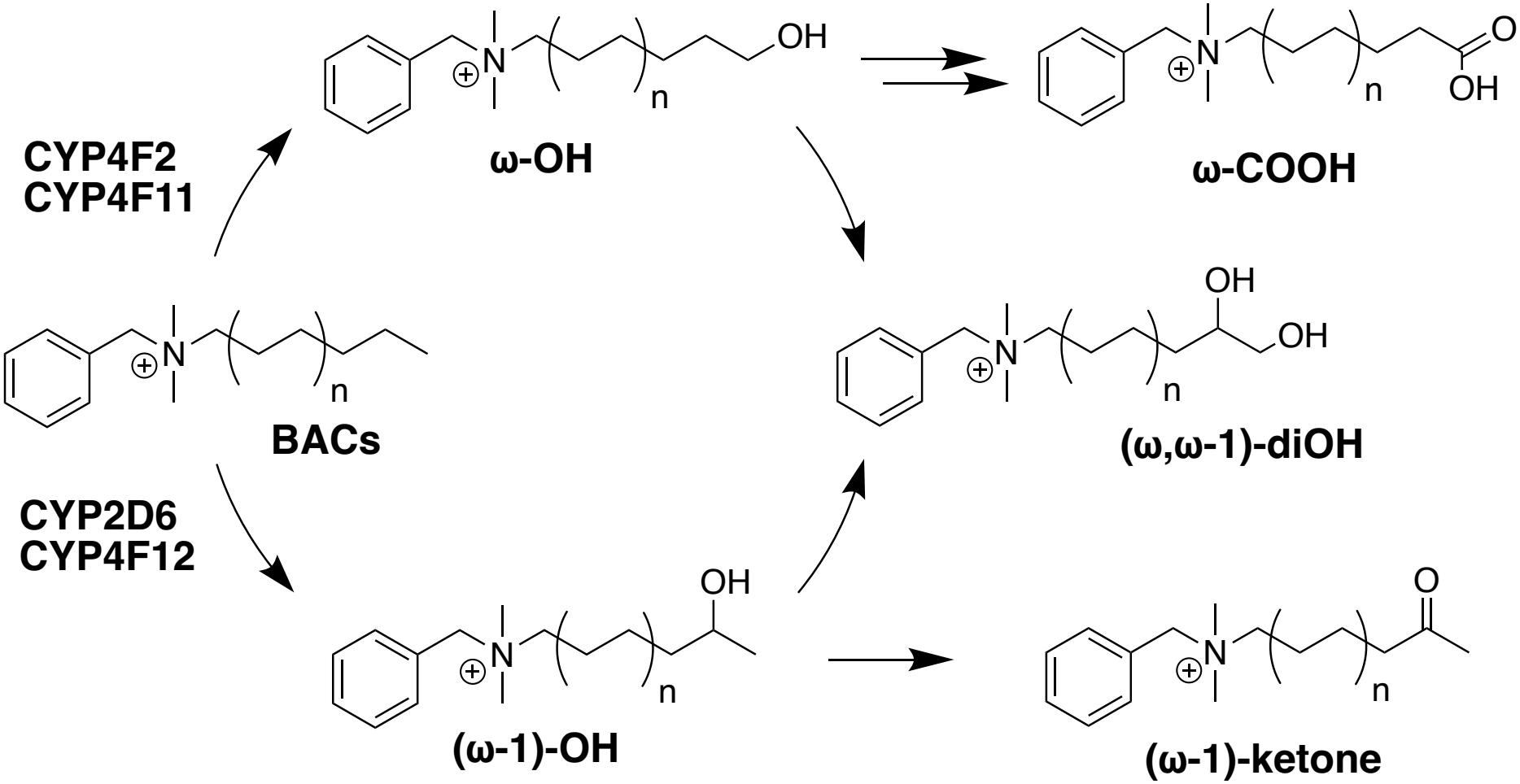
Metabolic pathway of benzalkonium chlorides.

CYP4F2 is highly expressed in the human liver, with an average content of approximately 14.3 pmol/mg of human liver microsomal protein, with lower expression in the small intestine and kidney.^19–21^ The *CYP4F2* gene is highly polymorphic, with the well characterized *CYP4F2*3* variant (c.1297G>A, p.V433M, rs2108622) present at an allele frequency of approximately 30% in Caucasian populations.^22,23^ Functionally, this V433M mutation was associated with decreased CYP4F2 protein levels and reduced enzymatic activity in the human liver.^24,25^ Clinically, this reduction drives significant interindividual variability in the required maintenance dose of warfarin.^26^ For a widespread, bioaccumulating environmental toxicant like BAC, this genetic clearance defect could lead to chronic, low-grade accumulation over a lifetime. Therefore, individuals carrying the *\*3* allele with reduced hepatic CYP4F2 capacity may exhibit reduced BAC clearance, heightening their vulnerability to systemic toxicity.

However, the impact of the *CYP4F2* polymorphism on BAC metabolism and its dependence on alkyl chain length remain poorly understood. This study utilized genotyped human liver microsomes (HLM) to evaluate the impact of the *CYP4F2\**3 polymorphism on the metabolism of shorter-chain (C12) and longer-chain (C16) BAC and assessed the contribution of CYP2D6 by adding the specific inhibitor quinidine (QUN).

## Materials and Methods

### Materials

Optima LC-MS grade acetonitrile, water, formic acid, and ammonium formate used in liquid chromatography were purchased from Fisher Scientific (Santa Clara, CA). BACs of various alkyl chain lengths (C8-, C12-, C14-, and C16-BAC), and all synthetic reagents and starting materials were purchased from Sigma-Aldrich (St. Louis, MO). Deuterated internal standards (d7-C10-BAC, d7-C12-BAC, d7-C14-BAC, and d7-C16-BAC) were synthesized according to previously established methods.^27^ Reduced NADPH co-factor was purchased from Oriental Yeast (Tokyo, Japan).

### *In Vitro* HLM incubation

The preparation of human liver microsomes was accomplished by the procedure of Alade *et al.*^24^ Genotyped HLM from 30 different donors with *CYP4F2* gene variants were divided into alleles causing normal (*\*1/*1*), decreased (*\*1/*3*), and severely decreased (*\*3/*3*) activity (10 individuals for each genotype), and the HLM from the 10 donors in each group were pooled for the incubations. C12 and C16-BACs (1 μM) incubations with pooled HLM (0.2 mg/mL for C12-BAC, 0.4 mg/mL for C16-BAC) were performed with triplicate at 37°C and pH 7.4 in 100 mM potassium phosphate buffer. Incubation time was 10 minutes (C12-BAC) or 20 minutes (C16-BAC). The protein concentration and incubation time for each BAC were selected based on its metabolic half-life in HLM, which increases with alkyl chain length.^16^ Quinidine (QUN, 1 μM) was applied to incubations run in parallel. BACs remaining, ω-oxidation, ω-OH, ω-COOH, (ω-1)-oxidation, (ω-1)-OH, and (ω-1)-ketone concentrations in HLM were quantified by LC-MS/MS.^16^ The abundance of hepatic CYP4F2 and CYP4F11 in liver microsomes was also quantified by Alade *et al.*^24^

### Quantification of BAC metabolites by LC-MS/MS

Quantification of BAC metabolites was determined via Acquity UPLC system coupled with Synapt XS Ion Mobility Time-of-Flight (Q-TOF) Mass Spectrometer (Waters Corporation, Milford, MA). Analyte separation was performed at a flow rate of 0.400 mL/min on a Thermo Hypersil GOLD C18 column (100×2.1 mm, 1.9-μm particle size) at room temperature. The mobile phase consisted of solvent A (0.1% formic acid, 2 mM ammonium formate in water) and solvent B (acetonitrile). Analyte-specific 14-minute gradient elutions were applied as follows: for C12-BAC, 0 min, 20% B; 10 min, 80% B; 11–12 min, 100% B; 12.5–14 min, 20% B; and for C16-BAC, 0 min, 30% B; 10 min, 80% B; 11–12 min, 100% B; 12.5–14 min, 30% B.

TOF mass spectrometry was operated in ESI (+) mode with source temperature of 150°C and capillary voltage set at 2.5 kV. Additional source parameters were set as desolvation temperature: 500°C, cone gas flow: 50 L/h, nebulizer gas flow: 6.5 bar, desolvation gas flow: 1000 L/h, cone voltage: 30 V, and source offset: 10 V. Ions of m/z value in the 50-1200 range were acquired with the mass analyzer set to “Resolution” mode. The mass detector was calibrated using sodium formate cluster ions by infusing a sodium formate solution. During data acquisition, leucine-enkephalin lock mass (MH^+^ 556.2771 m/z) was sampled at regular intervals and applied as a mass correction reference. The resulting peak areas were integrated using TargetLynx application manager in MassLynx Mass Spectrometry Software (Waters Corporation).

### Data analysis

Concentrations are normalized by -NADPH control. The concentration of ω-oxidation is the sum of ω-OH and ω-COOH concentrations; (ω-1)-oxidation is the sum of (ω-1)-OH and (ω-1)-ketone concentrations. Data are presented as the arithmetic mean ± standard deviation (SD) of three independent incubations (n=3) of each pooled HLM. Statistical analysis was performed using GraphPad Prism (GraphPad Software Inc., San Diego, CA). Statistical significance of groups was determined using two-way ANOVA followed by multiple comparisons with a Tukey’s correction: p≤0.05 (*); p≤0.01 (**); p≤0.001 (***); p ≤0.0001 (****). Protein abundance (Figure 3.2) was analyzed by two-way ANOVA followed by Šídák’s multiple comparisons test. The CYP2D6 contribution to parent BAC depletion was calculated as the increase in parent BAC remaining with QUN divided by the percentage of parent BAC depleted without QUN, and the (ω-1) share of measured metabolites was calculated from mean values as (ω-1)-oxidation divided by the sum of ω- and (ω-1)-oxidation.

## Results

### Protein abundance of CYP4F2 and CYP4F11 in HLM

The protein abundance of CYP4F2 and CYP4F11 in *CYP4F2*1/*1*, *\*1/*3*, and *\*3/*3* HLM is shown in Figure 2. Relative to *\*1/*1* HLM, mean CYP4F2 abundance in *\*1/*3* HLM was largely unchanged, whereas *\*3/*3* HLM showed a significant decrease, with CYP4F2 abundance at 23% of the *\*1/*1* level. CYP4F11 abundance in *\*1/*3* and *\*3/*3* HLM was similar to that in *\*1/*1* HLM. Mean CYP4F11 abundance was lower in *\*3/*3* HLM, but this decrease was not statistically significant given the high inter-individual variability. Therefore, the *CYP4F2*3* allele reduced CYP4F2 protein abundance in HLM but did not significantly affect CYP4F11 abundance. The CYP4F2 to CYP4F11 abundance ratio was above 3 in *\*1/*1* and *\*1/*3* HLM, whereas CYP4F2 and CYP4F11 were present at comparable levels in *\*3/*3* HLM (Figure 2).

**Figure 2.**
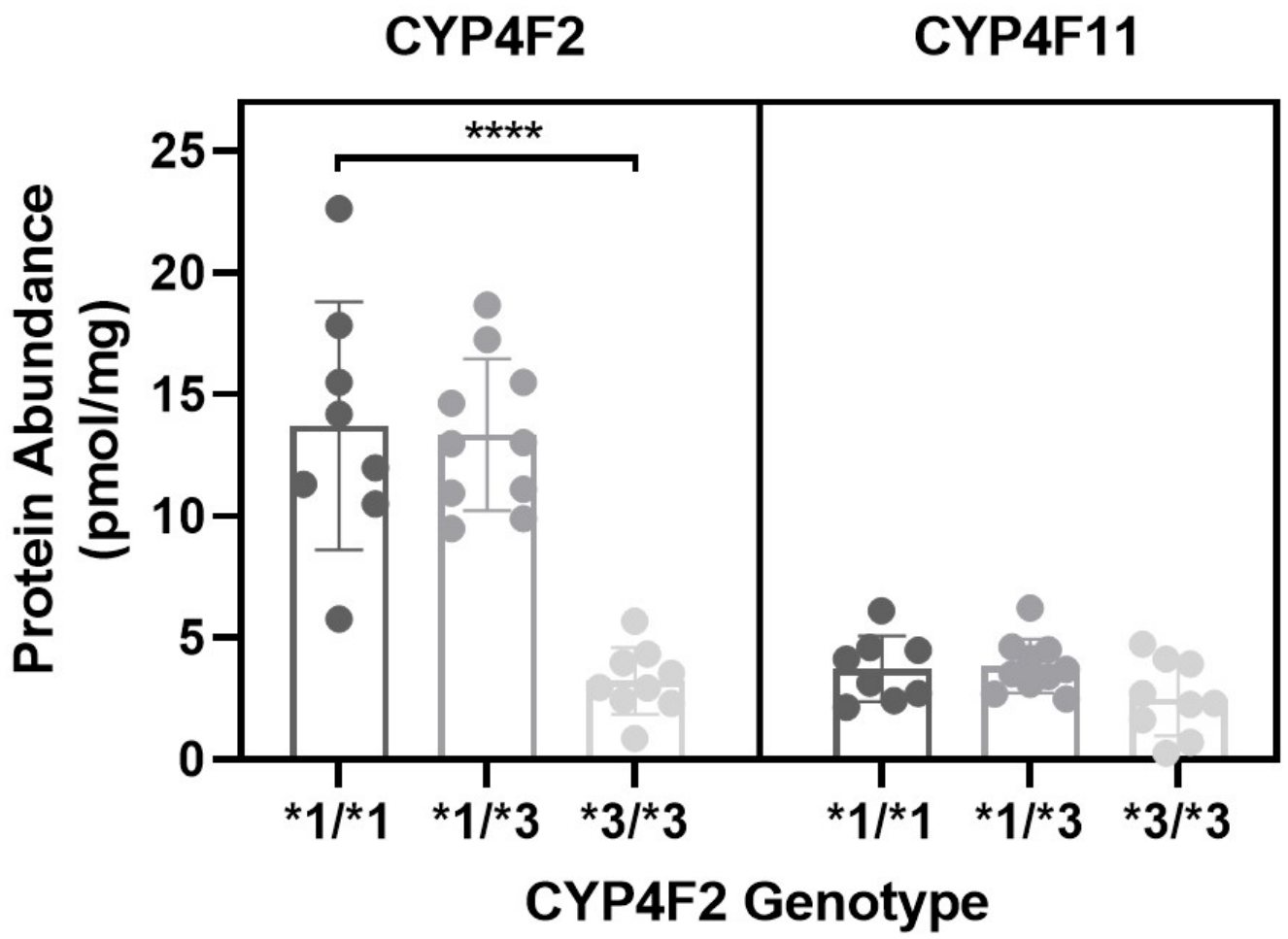
The impact of the CYP4F2*3 polymorphism on CYP4F2 and CYP4F11 protein abundance in genotyped HLM. Protein expressions of CYP4F11 (left panel) and CYP4F2 (right panel) of HLM for *1/*1, *1/*3, and *3/*3 variants CYP4F2*3 genotypes (n = 10 donors per group). Protein abundance is expressed as pmol/mg of microsomal protein. Solid bars represent the mean abundance for each genotype, with overlaid symbols indicating the individual donor measurements.

### Impact of *CYP4F2* genotype on parent BAC depletion

To evaluate the influence of *CYP4F2* genotype on overall BAC metabolism, in vitro depletion of C12-BAC and C16-BAC was measured in genotyped HLM, with each genotype pooled from 10 different donors. As shown in Figure 3, the percentage of parent C16-BAC remaining was 65.9% in *\*3/*3* HLM, which was significantly higher than those in both *\*1/*1* (29.2%) and *\*1/*3* HLM (37.1%; not significantly different from *\*1/*1*) (Table 1). In contrast, the *CYP4F2*3* allele did not significantly affect C12-BAC depletion. The average levels of the remaining parent C12-BAC were higher in both *\*1/*3* and *\*3/*3* HLM than in *\*1/*1* HLM, but these differences were not statistically significant.

**Figure 3.**
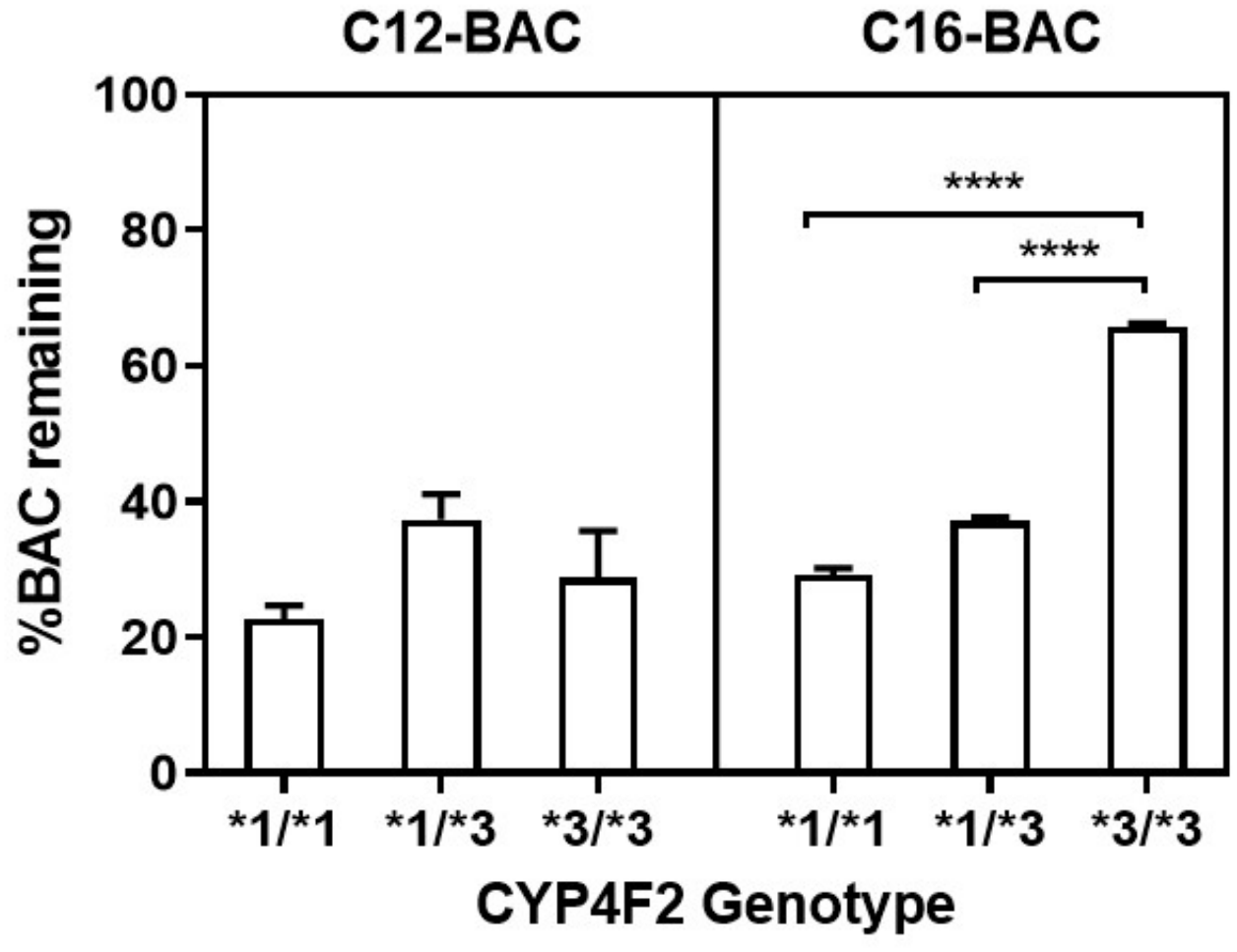
The impact of the CYP4F2*3 polymorphism on C12- and C16-BAC depletion in HLM. Depletion of C12-BAC and C16-BAC (1 μM) was measured in NADPH-supplemented HLM (0.2 and 0.4 mg/mL, respectively) with *CYP4F2* genotype *1/*1, *1/*3, and *3/*3. Incubations were carried out for 10 minutes (C12-BAC) or 20 minutes (C16-BAC) at 37°C. The y-axis displays the percentage of parent BAC remaining relative to the respective -NADPH control incubations. Data represent the mean ± SD (n=3).

**Table 1.** Effect of QUN on parent BAC remaining and CYP2D6 contribution to parent BAC depletion in CYP4F2 genotyped HLM. CYP2D6 contribution is the increase in parent BAC remaining with QUN divided by the percentage of parent BAC depleted without QUN, calculated from mean values. All values are expressed as a percentage of the initial BAC concentration and presented as mean ± SD (n = 3).

|  | **C12-BAC** |  |  | **C16-BAC** |  |  |
|  | *1/*1 | *1/*3 | *3/*3 | *1/*1 | *1/*3 | *3/*3 |
|---|---|---|---|---|---|---|
| -QUN | 22.6 ± 2.1 | 37.4 ± 3.7 | 28.8 ± 6.9 | 29.2 ± 1.0 | 37.1 ± 0.6 | 65.9 ± 0.4 |
| +QUN | 34.8 ± 2.9 | 57.8 ± 8.6 | 43.7 ± 10.1 | 34.3 ± 0.7 | 51.1 ± 11.3 | 71.8 ± 1.7 |
| CYP2D6 contribution | 15.7 ± 4.4 | 32.7 ± 14.3 | 20.9 ± 16.1 | 7.3 ± 1.6 | 22.2 ± 18.0 | 17.2 ± 5.1 |

### Impact of *CYP4F2* genotype on BAC ω-oxidation

The impact of *CYP4F2* genotype on ω-oxidation was compared across the genotyped HLM (Figure 4). The effect of the *CYP4F2*3* allele on the primary ω-OH metabolite was relatively small. C12-BAC ω-OH formation differed significantly only between *\*1/*1* and *\*3/*3* HLM, with no significant difference between *\*1/*1* and *\*1/*3* HLM or between *\*1/*3* and *\*3/*3* HLM. For C16-BAC, ω-OH formation did not differ significantly among the three genotypes (Figure 4A).

**Figure 4.**
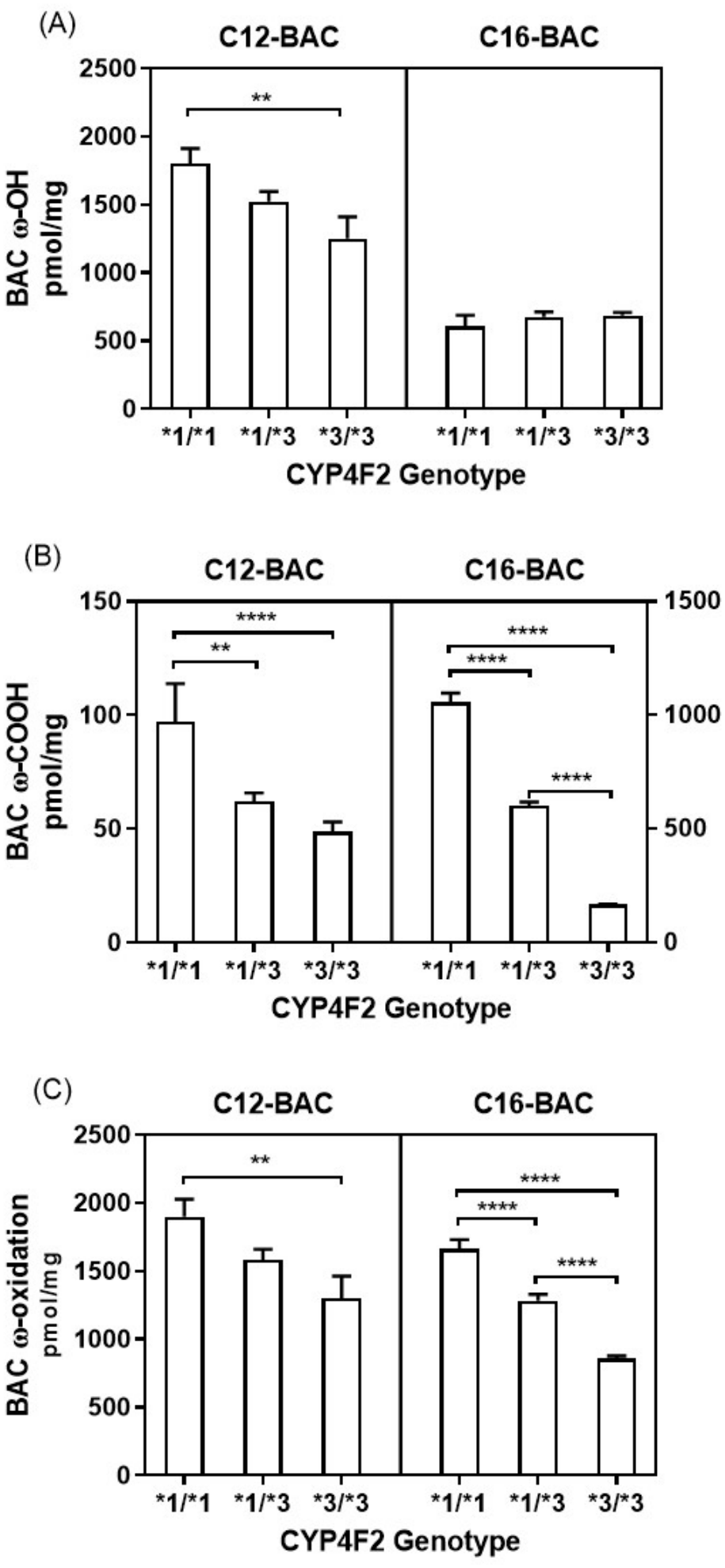
Impact of the CYP4F2*3 polymorphism on C12- and C16-BAC ω-oxidation. The amounts of ω-oxidation metabolites formed were quantified for C12-BAC and C16-BAC. Panels display the formation of (A) the primary ω-OH metabolite, (B) the sequential ω-COOH metabolite, and (C) the resulting total ω-oxidation (the sum of ω-OH and ω-COOH). In panel (B), the left y-axis applies to C12-BAC and the right y-axis to C16-BAC. Data represent the mean ± SD (n=3).

In contrast, formation of the sequential metabolite ω-COOH was affected by *CYP4F2* genotype in a chain-length-dependent manner (Figure 4B). For both C12- and C16-BAC, ω-COOH formation was significantly lower in *\*1/*3* and *\*3/*3* HLM than in *\*1/*1* HLM, but the magnitude differed. For C16-BAC, ω-COOH formation was reduced by 42.9% in *\*1/*3* HLM and 84.1% in *\*3/*3* HLM relative to *\*1/*1* HLM. For C12-BAC, the reductions were smaller (35.9% and 49.7%, respectively). Furthermore, C16-BAC ω-COOH formation was 72.1% lower in *\*3/*3* HLM than in *\*1/*3* HLM, whereas C12-BAC ω-COOH formation did not differ significantly between these two genotypes. The ratio of ω-COOH to ω-OH differed between the two BACs. For C16-BAC, it was 1.7, 0.9, and 0.2 in *\*1/*1*, *\*1/*3*, and *\*3/*3* HLM, respectively. In contrast, for C12-BAC, ω-COOH formation was more than 20-fold lower than that of ω-OH. Consequently, differences in sequential metabolism influenced total ω-oxidation (the sum of ω-OH and ω-COOH). Because of this difference in sequential metabolism, the effects on ω-OH and ω-COOH contributed differently to total ω-oxidation.

Total ω-oxidation was significantly lower in *\*3/*3* HLM than in *\*1/*1* HLM for both C12- and C16-BAC (Figure 4C). For C12-BAC, this decrease was consistent with the significantly lower ω-OH and ω-COOH formation in *\*3/*3* HLM, and the difference between *\*1/*1* and *\*1/*3* HLM was not significant. In contrast, C16-BAC total ω-oxidation decreased by 22.9% in *\*1/*3* HLM and 48.5% in *\*3/*3* HLM relative to *\*1/*1* HLM, with significant differences among all three genotypes. This reduction occurred even though ω-OH formation did not differ among genotypes, and reflects the substantial decrease in ω-COOH.

### Impact of *CYP4F2* genotype on BAC (ω-1)-oxidation

The impact of the *CYP4F2*3* allele on C12- and C16-BAC (ω-1)-OH formation is also different (Figure 5A). For C12-BAC, (ω-1)-OH formation showed no consistent genotype-dependent trend, with slightly higher levels in *\*1/*3* HLM and lower levels in *\*3/*3* HLM relative to *\*1/*1* HLM, neither of which was statistically significant, although (ω-1)-OH formation was significantly lower in *\*3/*3* than in *\*1/*3* HLM. In contrast, C16-BAC (ω-1)-OH formation increased by 1.9-fold in *\*1/*3* HLM and 3.1-fold in *\*3/*3* HLM relative to *\*1/*1* HLM, with significant differences among all three genotypes.

**Figure 5.**
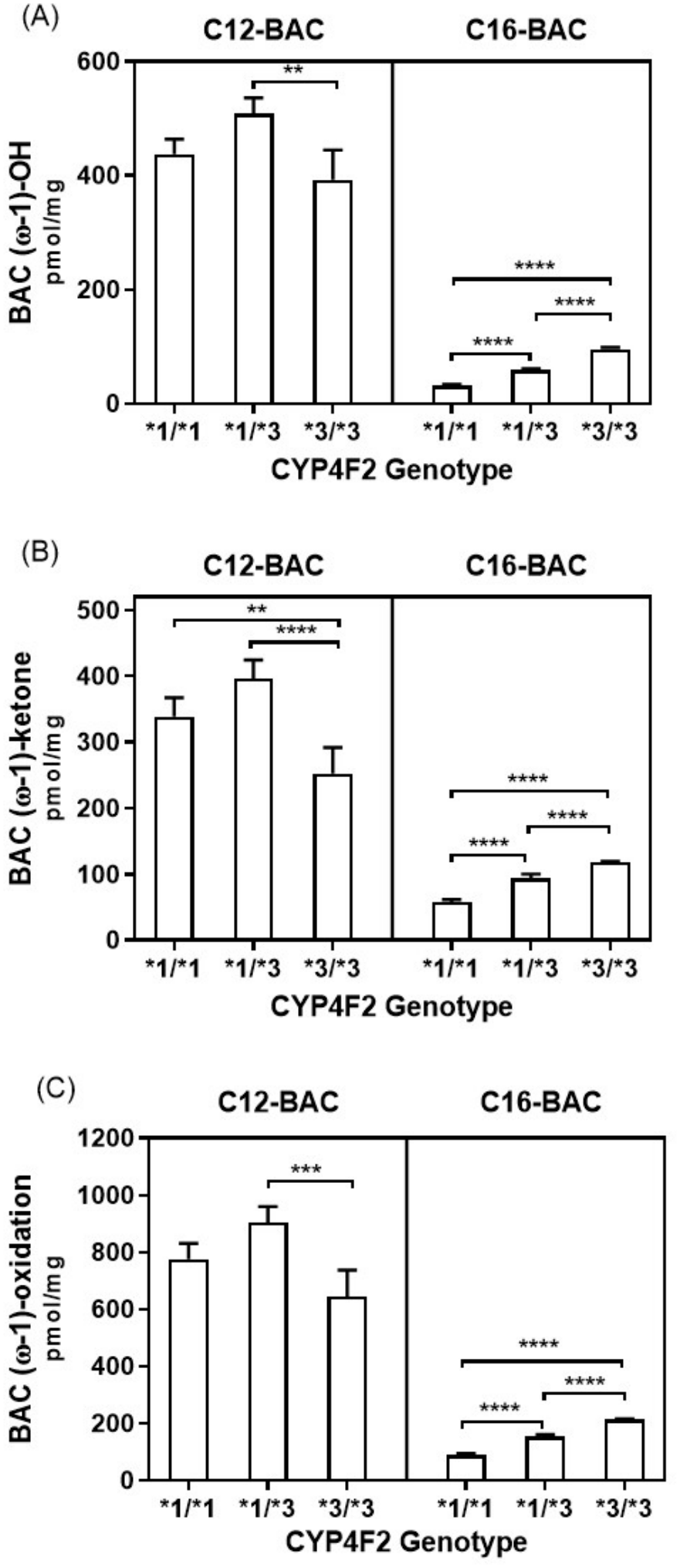
Impact of the CYP4F2*3 polymorphism on C12- and C16-BAC (ω-1)-oxidation. The amounts of (ω-1)-oxidation metabolites formed were quantified for C12-BAC and C16-BAC. Panels display the formation of (A) the (ω-1)-OH metabolite, (B) the (ω-1)-ketone metabolite, and (C) the total (ω-1)-oxidation. Data represent the mean ± SD (n=3).

The sequential (ω-1)-ketone metabolites formed in amounts comparable to their respective (ω-1)-OH metabolites for both chain lengths. For C12-BAC, (ω-1)-ketone formation was significantly lower in *\*3/*3* HLM than in *\*1/*1* and *\*1/*3* HLM, whereas *\*1/*3* HLM did not differ significantly from *\*1/*1* HLM. For C16-BAC, as with (ω-1)-OH, (ω-1)-ketone formation was significantly higher in both *\*1/*3* and *\*3/*3* HLM than in *\*1/*1* HLM (Figure 5B).

Accordingly, total (ω-1)-oxidation [sum of (ω-1)-OH and (ω-1)-ketone] showed a chain-length dependent response to *CYP4F2* genotype (Figure 5C). For C12-BAC, total (ω-1)-oxidation did not differ significantly between *\*1/*1* HLM and either *\*3*-carrying genotype, but showed a significant difference between *\*1/*3* and *\*3/*3* HLM. For C16-BAC, total (ω-1)-metabolite formation increased significantly, by 1.7-fold in *\*1/*3* HLM and 2.4-fold in *\*3/*3* HLM relative to *\*1/*1* HLM. In *\*1/*1* HLM, (ω-1)-oxidation accounted for 29.0% of the measured C12-BAC metabolites but only 5.1% of the measured C16-BAC metabolites, and this share for C16-BAC increased to 10.7% in *\*1/*3* HLM and 20.0% in *\*3/*3* HLM (Table 2).

**Table 2.**
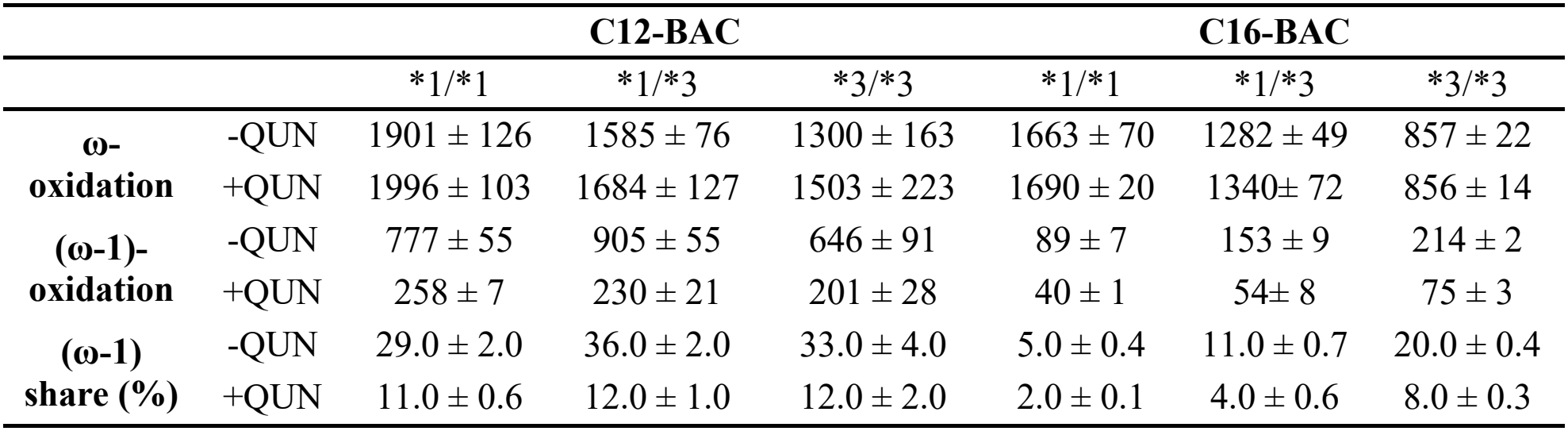
Effect of QUN on ω- and (ω-1)-oxidation of C12- and C16-BAC in CYP4F2-genotyped HLM. Amounts of oxidative metabolites are expressed in pmol/mg HLM protein, and the (ω-1) share (%) is calculated from mean values as (ω-1)-oxidation divided by the sum of ω- and (ω-1)-oxidation. Values are mean ± SD (n = 3).

|  |  | **C12-BAC** |  |  | **C16-BAC** |  |  |
|  |  | *1/*1 | *1/*3 | *3/*3 | *1/*1 | *1/*3 | *3/*3 |
|---|---|---|---|---|---|---|---|
| **ω-oxidation** | -QUN | 1901 ± 126 | 1585 ± 76 | 1300 ± 163 | 1663 ± 70 | 1282 ± 49 | 857 ± 22 |
|  | +QUN | 1996 ± 103 | 1684 ± 127 | 1503 ± 223 | 1690 ± 20 | 1340± 72 | 856 ± 14 |
| **(ω-1)-oxidation** | -QUN | 777 ± 55 | 905 ± 55 | 646 ± 91 | 89 ± 7 | 153 ± 9 | 214 ± 2 |
|  | +QUN | 258 ± 7 | 230 ± 21 | 201 ± 28 | 40 ± 1 | 54± 8 | 75 ± 3 |
| **(ω-1) share (%)** | -QUN | 29.0 ± 2.0 | 36.0 ± 2.0 | 33.0 ± 4.0 | 5.0 ± 0.4 | 11.0 ± 0.7 | 20.0 ± 0.4 |
|  | +QUN | 11.0 ± 0.6 | 12.0 ± 1.0 | 12.0 ± 2.0 | 2.0 ± 0.1 | 4.0 ± 0.6 | 8.0 ± 0.3 |

### The impact of CYP2D6 inhibition on BAC metabolism in *CYP4F2* genotyped HLM

To evaluate the contribution of CYP2D6, incubations were performed in parallel with the selective CYP2D6 inhibitor QUN. The average CYP2D6 activity scores of the donors in the *CYP4F2*1/*1*, *\*1/*3*, and *\*3/*3* groups were similar (1.4, 1.45, and 1.2, respectively).^28,29^ Overall, QUN increased the percentage of parent BAC remaining in all genotypes for both BACs (Figure 6A, Table 1), although the increase reached statistical significance only for C12-BAC in *\*1/*3* HLM, from 37.4% to 57.8%. For C16-BAC, the increases with QUN were not statistically significant, and the genotype-dependent decrease in C16-BAC depletion was preserved in the presence of QUN. Expressed as a fraction of the parent BAC depleted in the absence of QUN, the CYP2D6 contribution to parent depletion was 15.7%, 32.7%, and 20.9% for C12-BAC and 7.3%, 22.2%, and 17.2% for C16-BAC in *CYP4F2*1/*1*, *\*1/*3*, and *\*3/*3* HLM, respectively, and was higher for C12-BAC than for C16-BAC in each genotype (Table 1).

**Figure 6.**
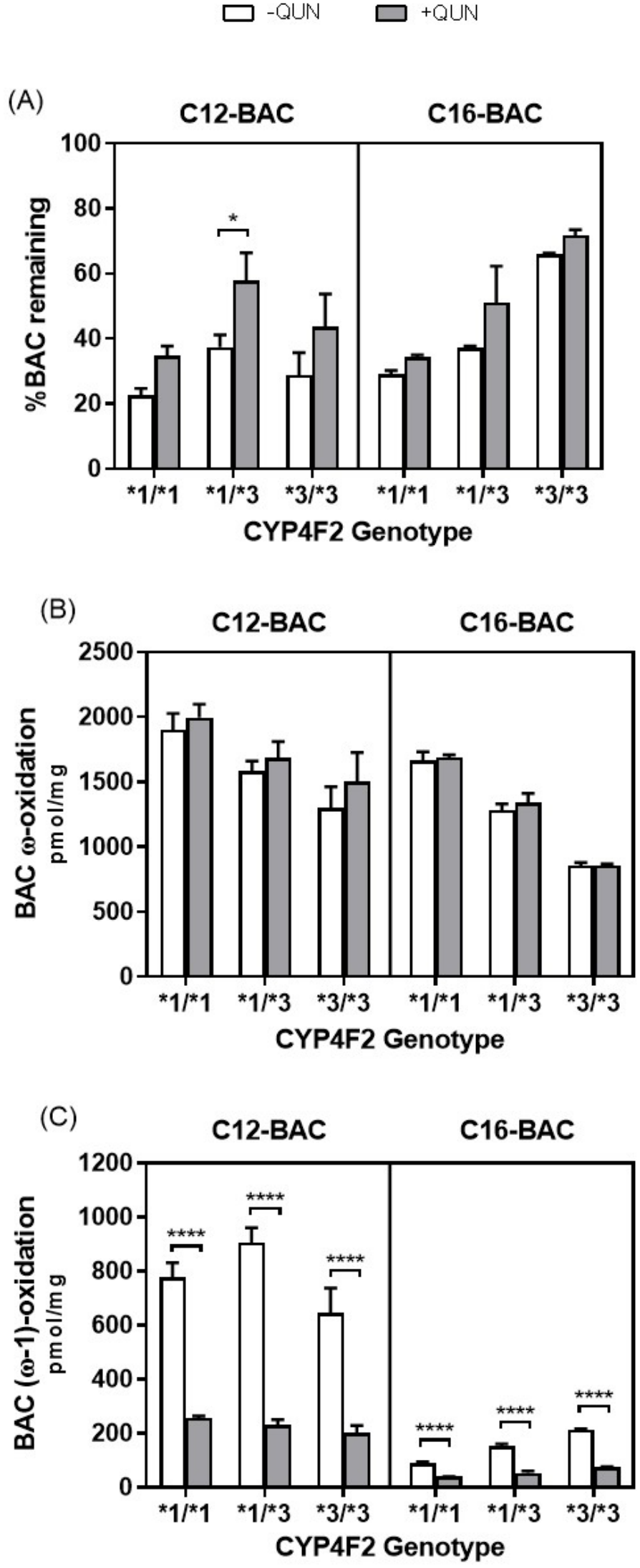
Impact of CYP2D6 Inhibition on C12- and C16-BAC metabolism in CYP4F2 genotyped HLM. The (A) parent BAC remaining (%), (B) total ω-oxidation, and (C) total (ω-1)-oxidation in the absence (white) and presence (grey) of the CYP2D6 inhibitor QUN. Data represent the mean ± SD (n=3).

QUN did not significantly change total ω-oxidation of C12- or C16-BAC in any genotype (Figure 6B). In contrast, QUN significantly decreased total (ω-1)-oxidation of both C12- and C16-BAC in all three genotypes (Figure 6C). The magnitude of inhibition was greater for C12-BAC than for C16-BAC in each genotype: QUN reduced total (ω-1)-oxidation by 66.8%, 74.6%, and 68.9% for C12-BAC and by 55.1%, 64.7%, and 65.0% for C16-BAC in *\*1/*1*, *\*1/*3*, and *\*3/*3* HLM, respectively. Individual metabolite data with and without QUN are shown in Figure 7.

**Figure 7.**
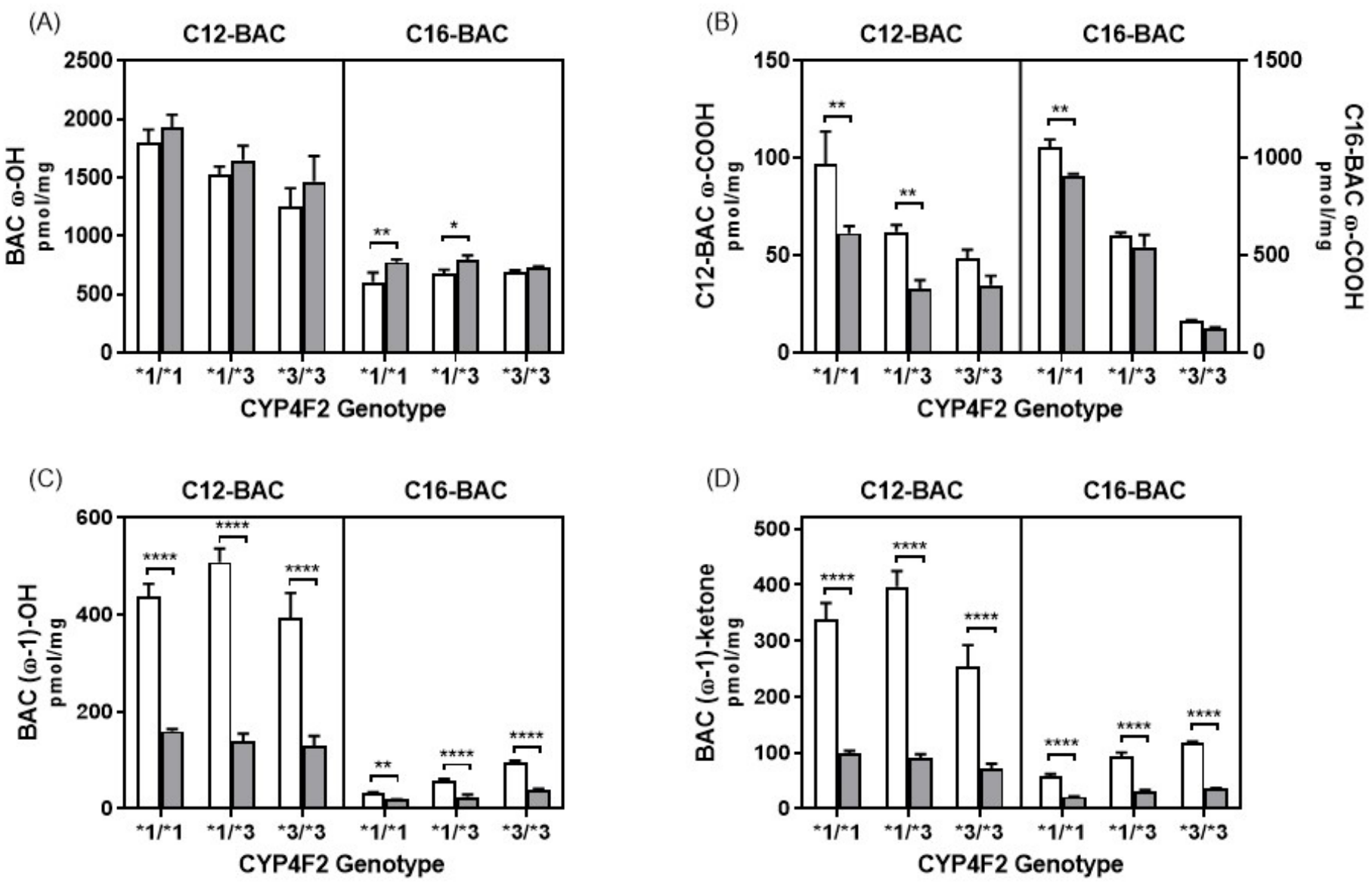
Impact of CYP2D6 inhibition on individual ω- and (ω-1)-oxidation metabolites of C12- and C16-BAC in CYP4F2 genotyped HLM. Formation of (A) ω-OH metabolites, (B) ω-COOH metabolite, (C) (ω-1)-OH metabolite, and (D) (ω-1)-ketone metabolite in the absence (white) and presence (grey) of the CYP2D6 inhibitor QUN. In panel B, the left y-axis applies to C12-BAC and the right y-axis to C16-BAC. Data represent the mean ± SD (n=3).

QUN lowered the absolute amount of (ω-1)-oxidation but largely preserved the genotype-dependent pattern observed in the absence of inhibitor. For C12-BAC, the difference between *\*1/*3* and *\*3/*3* HLM was no longer significant with QUN. For C16-BAC, (ω-1)-oxidation remained significantly higher in *\*3/*3* HLM than in *\*1/*1* HLM and *\*1/*3* HLM, whereas the difference between *\*1/*1* and *\*1/*3* HLM was no longer significant.

## Discussion

In this study, we examined how the common *CYP4F2*3* (V433M) polymorphism affects the hepatic metabolism of short-chain (C12) and long-chain (C16) BACs using genotyped HLM. The *\*3* allele significantly reduced CYP4F2 protein only in *\*3/*3* HLM, while leaving CYP4F11 protein levels largely unchanged. Functionally, the *\*3* allele lowered total ω-oxidation of both BACs in *\*3/*3* HLM, but parent BAC depletion was significantly reduced only for C16-BAC. These findings demonstrate that the *CYP4F2*3* allele alone can significantly reduce BAC metabolism, with a larger effect on the C16-BAC than C12-BAC, which supports our earlier finding that CYP4F2 contributes more to the metabolism of longer-chain BACs.^17^ Notably, ω-COOH formation for both C12- and C16-BAC, as well as total ω-oxidation of C16-BAC, were significantly reduced in *\*1/*3* HLM despite CYP4F2 protein abundance remaining largely unchanged relative to *\*1/*1* HLMs.

The ω-oxidation results suggest that CYP4F2 contributes to both the initial ω-hydroxylation and sequential carboxylation pathways. Because the measured ω-OH is the net of its formation and its further oxidation to ω-COOH, total ω-oxidation, the sum of ω-OH and ω-COOH, is a better indicator of CYP4F2 activity, and it was clearly impaired in *\*3* carriers. For C16-BAC, *CYP4F2* genotype decreased formation of the sequential metabolite ω-COOH but not the net ω-OH. This pattern can be most simply explained by reduced CYP4F2 activity lowering both the formation of ω-OH and its consumption, so that the net ω-OH remains similar. For C12-BAC, ω-COOH was a minor product; therefore, the reduction in total ω-oxidation in *\*3/*3* HLM was driven mainly by decreased ω-OH. Because the incubation times and protein concentrations differed between the BACs (see Methods), the current data cannot show whether C12-BAC or C16-BAC ω-OH is a better substrate for sequential carboxylation.

The (ω-1) pathway accounted for a substantially larger share of total oxidative metabolites for C12-BAC than for C16-BAC (Table 2), which suggests that this pathway is more important for the shorter-chain BAC. For C16-BAC, the *CYP4F2*3* allele caused a progressive, allele-dependent decrease in ω-oxidation accompanied by an increase in (ω-1)-oxidation, suggesting a compensatory increase in (ω-1)-oxidation when the primary pathway is impaired. This increase was small relative to the loss of ω-oxidation and could not restore total oxidative metabolism. Because the average CYP2D6 activity scores were closely balanced among the three pooled donor cohorts, the increased (ω-1)-oxidation of C16-BAC cannot be attributed to differences in CYP2D6 abundance between pools. In contrast, C12-BAC showed no consistent increase in (ω-1)-oxidation in *CYP4F2*3* carriers, in line with the smaller contribution of CYP4F2 to its metabolism.

Co-incubation with the selective inhibitor QUN confirmed that CYP2D6 is the primary driver of the ω-1 pathway for both substrates. QUN significantly inhibited total (ω-1)-oxidation across all genotypes by 67–75% for C12-BAC and 55–65% for C16-BAC, while leaving total *ω*-oxidation unaffected. The calculated contribution of CYP2D6 to parent depletion followed the same chain-length trend, indicating a greater contribution of CYP2D6 to the shorter chain substrate (Table 1). Because these contributions are expressed relative to total depletion, which is lower in *CYP4F2*3* carriers, higher values in *\*3* carriers do not by themselves indicate greater CYP2D6 activity. Importantly, the genotype-dependent decrease in C16-BAC depletion and *ω*-oxidation was unchanged whether QUN was present or absent, showing that the effect of the *CYP4F2*3* allele does not depend on CYP2D6 activity. However, because QUN raised the percentage of parent BAC remaining in every genotype, co-occurring reductions in CYP2D6 activity would be expected to further decrease BAC depletion in *CYP4F2*3* carriers.

Overall, the *CYP4F2*3* allele significantly reduces hepatic ω-oxidation in a chain-length-dependent manner, leading to impaired parent compound clearance specifically for the longer-chain C16-BAC. Because longer-chain BACs exhibit greater bioaccumulation potential and higher cytotoxicity, hepatic CYP-mediated clearance serves as an important detoxification mechanism. Consequently, individuals carrying the *\*3* allele, particularly *\*3/*3* homozygotes, may be more susceptible to chronic BAC exposure and bioaccumulation, and concurrent reduced CYP2D6 function may further increase this susceptibility.

## Acknowledgement

Research reported in this work was supported by the National Institute of Environmental Health Sciences of the National Institutes of Health under grant numbers R01ES031927 and R01ES035021. A total of 100 percent of this project was financed with federal funds. We thank the help of Justina C. Calamia for the isolation of human liver microsomes.

## Data Availability Statement

The authors declare that all the data supporting the findings of this study are contained within the paper.

## Author contributions

Linxi Zhu: Investigation, Formal analysis, Data curation, Visualization, Writing – original draft. Ryan P. Seguin: Conceptualization, Methodology, Validation, Supervision, Writing – review & editing. Nathan Alade: Investigation. Justina C. Calamia: Investigation. Kenneth E. Thummel: Funding acquisition, Supervision, Writing – review & editing. Libin Xu: Conceptualization, Funding acquisition, Project administration, Supervision, Writing – review & editing.

## References

1. McDonnell G, Russell AD. Antiseptics and Disinfectants: Activity, Action, and Resistance. Clin Microbiol Rev. 1999;12(1):147–179.

2. Holah JT, Taylor JH, Dawson DJ, Hall KE. Biocide use in the food industry and the disinfectant resistance of persistent strains of Listeria monocytogenes and Escherichia coli. Symp Ser Soc Appl Microbiol. 2002;(31):111S–120S.

3. Merchel Piovesan Pereira B, Tagkopoulos I. Benzalkonium Chlorides: Uses, Regulatory Status, and Microbial Resistance. Appl Environ Microbiol. 2019;85(13):e00377–19. doi:10.1128/AEM.00377-19

4. Zheng G, Webster TF, Salamova A. Quaternary Ammonium Compounds: Bioaccumulation Potentials in Humans and Levels in Blood before and during the COVID-19 Pandemic. Environ Sci Technol. 2021;55(21):14689–14698. doi:10.1021/acs.est.1c01654

5. Li ZM, Kannan K. Quaternary Ammonium Compounds in Paired Human Urine and Feces: Relative Significance of Biliary Elimination. Environ Sci Technol Lett. 2024;11(6):533–538. doi:10.1021/acs.estlett.4c00372

6. Li ZM, Lakuleswaran M, Kannan K. LC-MS/MS methods for the determination of 30 quaternary ammonium compounds including benzalkonium and paraquat in human serum and urine. J Chromatogr B Analyt Technol Biomed Life Sci. 2023;1214:123562. doi:10.1016/j.jchromb.2022.123562

7. Nguyen R, Seguin RP, Ross DH, et al. Development and Application of a Multidimensional Database for the Detection of Quaternary Ammonium Compounds and Their Phase I Hepatic Metabolites in Humans. Environ Sci Technol. 2024;58(14):6236–6249. doi:10.1021/acs.est.3c10845

8. Purohit A, Kopferschmitt-Kubler MC, Moreau C, Popin E, Blaumeiser M, Pauli G. Quaternary ammonium compounds and occupational asthma. Int Arch Occup Environ Health. 2000;73(6):423–427. doi:10.1007/s004200000162

9. Zhang L, Wang YJ, Ma YH, Zhao GD, Zhang BX. Case Report: Systemic contact dermatitis caused by benzalkonium chloride in a family (a child and parents). Front Pediatr. 2025;13:1531992. doi:10.3389/fped.2025.1531992

10. Sarkar J, Chaudhary S, Namavari A, et al. Corneal neurotoxicity due to topical benzalkonium chloride. Invest Ophthalmol Vis Sci. 2012;53(4):1792–1802. doi:10.1167/iovs.11-8775

11. Hrubec TC, Melin VE, Shea CS, et al. Ambient and Dosed Exposure to Quaternary Ammonium Disinfectants Causes Neural Tube Defects in Rodents. Birth Defects Res. 2017;109(14):1166–1178. doi:10.1002/bdr2.1064

12. Herron J, Reese RC, Tallman KA, Narayanaswamy R, Porter NA, Xu L. Identification of Environmental Quaternary Ammonium Compounds as Direct Inhibitors of Cholesterol Biosynthesis. Toxicol Sci. 2016;151(2):261–270. doi:10.1093/toxsci/kfw041

13. Herron JM, Hines KM, Tomita H, Seguin RP, Cui JY, Xu L. Multiomics Investigation Reveals Benzalkonium Chloride Disinfectants Alter Sterol and Lipid Homeostasis in the Mouse Neonatal Brain. Toxicol Sci Off J Soc Toxicol. 2019;171(1):32–45. doi:10.1093/toxsci/kfz139

14. Kera H, Fuke C, Usumoto Y, et al. Kinetics and distribution of benzalkonium compounds with different alkyl chain length following intravenous administration in rats. Leg Med. 2021;48:101821. doi:10.1016/j.legalmed.2020.101821

15. Xue Y, Hieda Y, Kimura K, Nishiyama T, Adachi T. Sensitive determination of benzalkonium chloride in blood and tissues using high-performance liquid chromatography with solid-phase extraction. Leg Med. 2002;4(4):232–238. doi:10.1016/S1344-6223(02)00036-6

16. Seguin RP, Herron JM, Lopez V, Dempsey JL, Xu L. Metabolism of Benzalkonium Chlorides by Human Hepatic Cytochromes P450. Chem Res Toxicol. 2019;32(12):2466–2478. doi:10.1021/acs.chemrestox.9b00293

17. Zhu L, Seguin RP, Lang D, Jungmann N, Stefanik K, Xu L. Chain Length-Dependent Atypical Kinetics in the CYP4F-Catalyzed ω-Oxidation of Benzalkonium Chlorides [Unpublished manuscript]. Department of Medicinal Chemistry, University of Washington.

18. Brzoska MN, Seguin RP, MacDonald JW, et al. Benzalkonium Chloride-Induced Nephrotoxicity in 2D Cultures and a Human Kidney-on-a-Chip System. Environ Sci Technol. Published online May 25, 2026. doi:10.1021/acs.est.5c15625

19. Edson KZ, Prasad B, Unadkat JD, et al. Cytochrome P450-Dependent Catabolism of Vitamin K: ω-Hydroxylation Catalyzed by Human CYP4F2 and CYP4F11. Biochemistry. 2013;52(46):8276–8285. doi:10.1021/bi401208m

20. Hirani V, Yarovoy A, Kozeska A, Magnusson RP, Lasker JM. Expression of CYP4F2 in human liver and kidney: assessment using targeted peptide antibodies. Arch Biochem Biophys. 2008;478(1):59–68. doi:10.1016/j.abb.2008.06.025

21. Zubiaur P, Rodríguez-Antona C, Boone EC, et al. PharmVar GeneFocus: CYP4F2. Clin Pharmacol Ther. 2024;116(4):963–975. doi:10.1002/cpt.3405

22. Caldwell MD, Awad T, Johnson JA, et al. CYP4F2 genetic variant alters required warfarin dose. Blood. 2008;111(8):4106–4112. doi:10.1182/blood-2007-11-122010

23. Shendre A, Brown TM, Liu N, et al. Race-specific influence of CYP4F2 on dose and risk of hemorrhage among warfarin users. Pharmacotherapy. 2016;36(3):263–272. doi:10.1002/phar.1717

24. Alade AN, Claw KG, McDonald MG, Prasad B, Rettie AE, Thummel KE. Cytochrome P450 Family 4F2 and 4F11 Haplotype Mapping and Association with Hepatic Gene Expression and Vitamin K Hydroxylation Activity. ACS Pharmacol Transl Sci. 2024;7(3):716–732. doi:10.1021/acsptsci.3c00287

25. Stec DE, Roman RJ, Flasch A, Rieder MJ. Functional polymorphism in human CYP4F2 decreases 20-HETE production. Physiol Genomics. 2007;30(1):74–81. doi:10.1152/physiolgenomics.00003.2007

26. McDonald MG, Rieder MJ, Nakano M, Hsia CK, Rettie AE. CYP4F2 Is a Vitamin K1 Oxidase: An Explanation for Altered Warfarin Dose in Carriers of the V433M Variant. Mol Pharmacol. 2009;75(6):1337–1346. doi:10.1124/mol.109.054833

27. Herron J, Reese RC, Tallman KA, Narayanaswamy R, Porter NA, Xu L. Identification of Environmental Quaternary Ammonium Compounds as Direct Inhibitors of Cholesterol Biosynthesis. Toxicol Sci. 2016;151(2):261–270. doi:10.1093/toxsci/kfw041

28. Gaedigk A, Sangkuhl K, Whirl-Carrillo M, Klein T, Leeder JS. Prediction of CYP2D6 phenotype from genotype across world populations. Genet Med. 2017;19(1):69–76. doi:10.1038/gim.2016.80

29. Dalton R, Lee S, Claw KG, et al. Interrogation of CYP2D6 Structural Variant Alleles Improves the Correlation Between CYP2D6 Genotype and CYP2D6-Mediated Metabolic Activity. Clin Transl Sci. 2020;13(1):147–156. doi:10.1111/cts.12695

